# Cooperative conformational changes during catalysis enable ultrasensitive regulation of human CTPS1 filaments

**DOI:** 10.64898/2026.12.01.770557

**Authors:** Eric M. Lynch, Justin M. Kollman

**Affiliations:** Department of Biochemistry, University of Washington, Seattle, WA, USA

## Abstract

Many metabolic enzymes assemble into filaments that regulate activity, but how polymerization enhances allosteric control remains incompletely understood. CTP synthase (CTPS), which catalyzes the final step of pyrimidine synthesis and is inhibited by its product CTP, assembles into filaments with species-specific architecture and regulation. CTPS filaments are built from a functional homotetramer, itself a classic example of cooperative allostery. Here, we investigate filaments of human CTPS1, a therapeutic target essential for proliferation of lymphocytes and some cancers. We visualize the dynamics of CTPS1 filaments during catalysis by cryoEM, mapping conformational states of each protomer to track coordinated transitions among neighbors. This uncovers rare states, defining the structural basis for cooperative inhibition of tetramers by CTP. Inhibitory conformational changes further transmit along filaments, enabling ultrasensitive cooperative regulation by CTP. CTPS1 and the housekeeping isoform CTPS2 are inhibited at different CTP concentrations, but both have ultrasensitive responses, indicating a shared cooperative switching mechanism tuned to distinct CTP thresholds. Our approach provides a general strategy for identifying cooperative transitions in large allosteric assemblies, and the mechanism of CTPS1 ultrasensitivity provides a framework for understanding precise allosteric control of enzyme filaments that undergo conformational switching.

## INTRODUCTION

Rapidly proliferating cells must expand their nucleotide pools to support increased DNA, RNA, and membrane lipid synthesis. CTP synthase 1 (CTPS1) is specifically upregulated in activated T- and B-lymphocytes and is essential for lymphocyte proliferation, where it functions to expand CTP pools^1^. Individuals lacking functional CTPS1 develop severe immunodeficiency^1^, and CTPS1 has recently emerged as a target for immunosuppression and lymphoid cancers^2–6^.

CTP synthase (CTPS) catalyzes the rate-limiting step in pyrimidine biosynthesis, the ATP-dependent conversion of UTP to CTP (Fig. 1). The enzyme is a homotetramer, with each monomer composed of a glutaminase domain and an amidoligase domain connected by an α-helical linker^7^. The glutaminase domain hydrolyzes glutamine to produce ammonia, while the amidoligase domain consumes ATP to phosphorylate UTP, forming a 4-phosphoryl UTP (4Pi-UTP) intermediate. Ammonia generated in the glutaminase domain is transferred to the amidoligase domain via an inter-domain tunnel and ligated to 4Pi-UTP to form CTP. CTPS is feedback-inhibited by CTP, which binds sites overlapping the UTP and ATP binding pockets^5,8–10^. Substrate and product binding drive a conserved conformational cycle: UTP and CTP, respectively, drive extension or compression of the tetramer interface and inward or outward rotation of the glutaminase domains relative to the amidoligase domains^11,12^.

**Figure 1:**
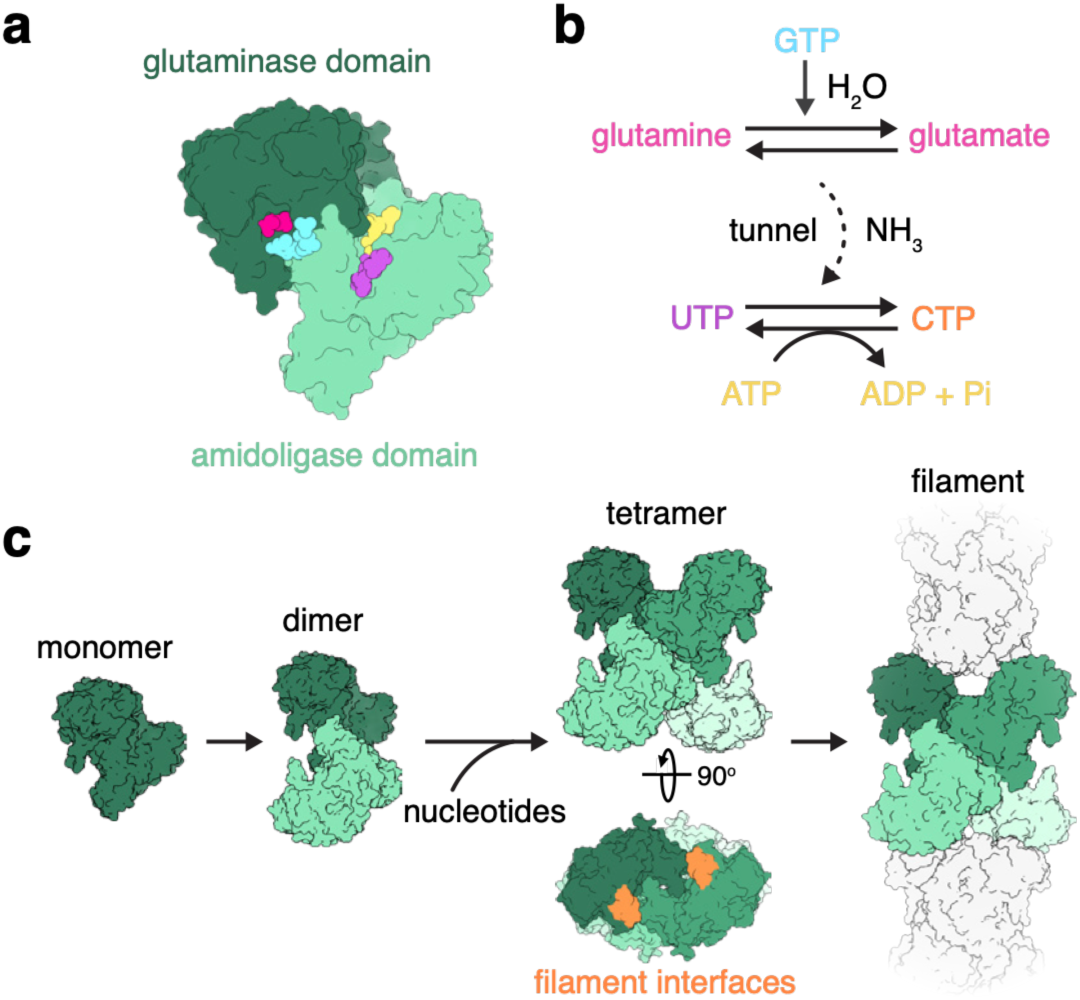
CTPS architecture, activity, and oligomerization. **a**, CTPS1 monomer colored by domain, and with ligands colored as in **b**. **b,** The reaction catalyzed by CTPS1. **c,** CTPS1 oligomerizes into dimers, tetramers, and filaments.

CTPS is allosterically activated by GTP, thus allowing the enzyme to integrate information about the levels of all four major ribonucleotides. GTP binds transiently in a cleft between the amidoligase and glutaminase domains during the catalytic cycle, where it simultaneously triggers glutamine hydrolysis and blocks ammonia from leaking through a solvent accessible opening in the inter-domain tunnel^8,13–15^. In the absence of GTP, glutamine-dependent CTP formation by CTPS is greatly reduced or undetectable^16–18^.

CTPS tetramers are further regulated by polymerization into filaments. The structures and functions of CTPS filaments vary substantially across species, but in all cases studied, filaments act to stabilize, prevent, or couple the conserved conformational changes intrinsic to the tetramer. CTP-binding promotes assembly of *E. coli* CTPS into inactive filaments, with interlocking contacts at the linker and glutaminase domains preventing transition to the active, substrate-bound conformation^12,19,20^. In contrast, CTPS filaments from *M. tuberculosis* are assemblies of substrate-bound tetramers, stacked in an orientation rotated approximately 90° relative to *E. coli* filaments, and resist feedback inhibition by CTP^21^. Eukaryotic CTPS filaments assemble differently, with tetramers stacking through a eukaryotic-specific helical insert in the glutaminase domain. Human, *Drosophila* and yeast CTPS can form filaments composed of tetramers in either the substrate- or product-bound conformations^8,10–12^. Yeast CTPS assembles through a distinct interface in a pH-dependent manner, resulting in a distinct filament architecture which reduces activity, likely by restricting motions required for efficient catalysis^10^.

Humans have two CTPS isoforms, CTPS1 and CTPS2, which differ in their regulation, filament formation, and physiological roles. CTPS2 is broadly expressed across tissues and functions as the “housekeeping” isoform. *In vitro*, CTPS1 is inhibited only at substantially higher CTP concentrations than CTPS2^5^, suggesting it remains active at cellular CTP levels that inhibit CTPS2 and thereby expands CTP pools during lymphocyte proliferation. CTPS2 filaments dynamically switch between the active and inactive conformation, linking the conformational— and thus activity—state of many subunits within a filament to produce highly cooperative regulation^11^. We previously observed that CTPS1 preferentially assembles into active filaments in the presence of substrates, while polymerizing less robustly in the presence of products, and more recently a structure of CTPS1 filaments bound to CTP and the glutamine analogue inhibitor 6-Diazo-5-oxo-L-norleucine (DON) was determined^11,12,22^. Whether CTPS1 filaments can similarly switch between these active and inactive conformations, and whether this yields highly cooperative regulation, remain open questions.

Here, we investigate these structural dynamics and cooperative conformational changes by performing cryoEM analysis of CTPS1 filaments undergoing catalysis. While our previous models of cooperativity in CTPS2 filaments were derived from interpolation between static structures, our present work generates an ensemble of CTPS1 structures allowing us to directly observe the cooperative transitions between active and inactive conformations. We isolate rare states, revealing that transition to the inhibited, CTP-bound state is highly cooperative, requiring all four monomers of a tetramer to simultaneously occupy the same inactive conformation.

Further, we show that these conformations are transmitted along filaments, producing a switch-like transition to the inhibited state despite the resistance of CTPS1 to CTP feedback inhibition. Together, these findings support a model in which CTPS1 and CTPS2 filaments employ a common cooperative switching mechanism, adapted to distinct CTP thresholds suited to their respective roles in proliferative and housekeeping metabolism.

## RESULTS

### CTPS1 filaments are dynamic

To investigate the motions associated with catalysis in CTPS1 filaments, we combined human CTPS1 with saturating substrates UTP, ATP, and glutamine and allosteric activator GTP, vitrified samples within 1 minute of reaction initiation to capture the enzyme during active turnover, then imaged them by cryoEM. For comparison, we performed an identical analysis with samples lacking GTP, where we observed greatly reduced (7-fold lower) catalytic activity (Supplementary Figs. 1-3). CryoEM imaging revealed that both samples formed filaments, as expected based on previous structural studies of CTPS1 in the presence of substrates^5,12^ (Fig. 2a, Supplementary Figs. 1 and 2). We determined consensus structures from the GTP and no-GTP datasets to 2.4Å resolution, though in both cases the outer portions of the glutaminase domains were significantly less well-resolved, indicating motion in these regions of the protein (Fig 2a).

**Figure 2:**
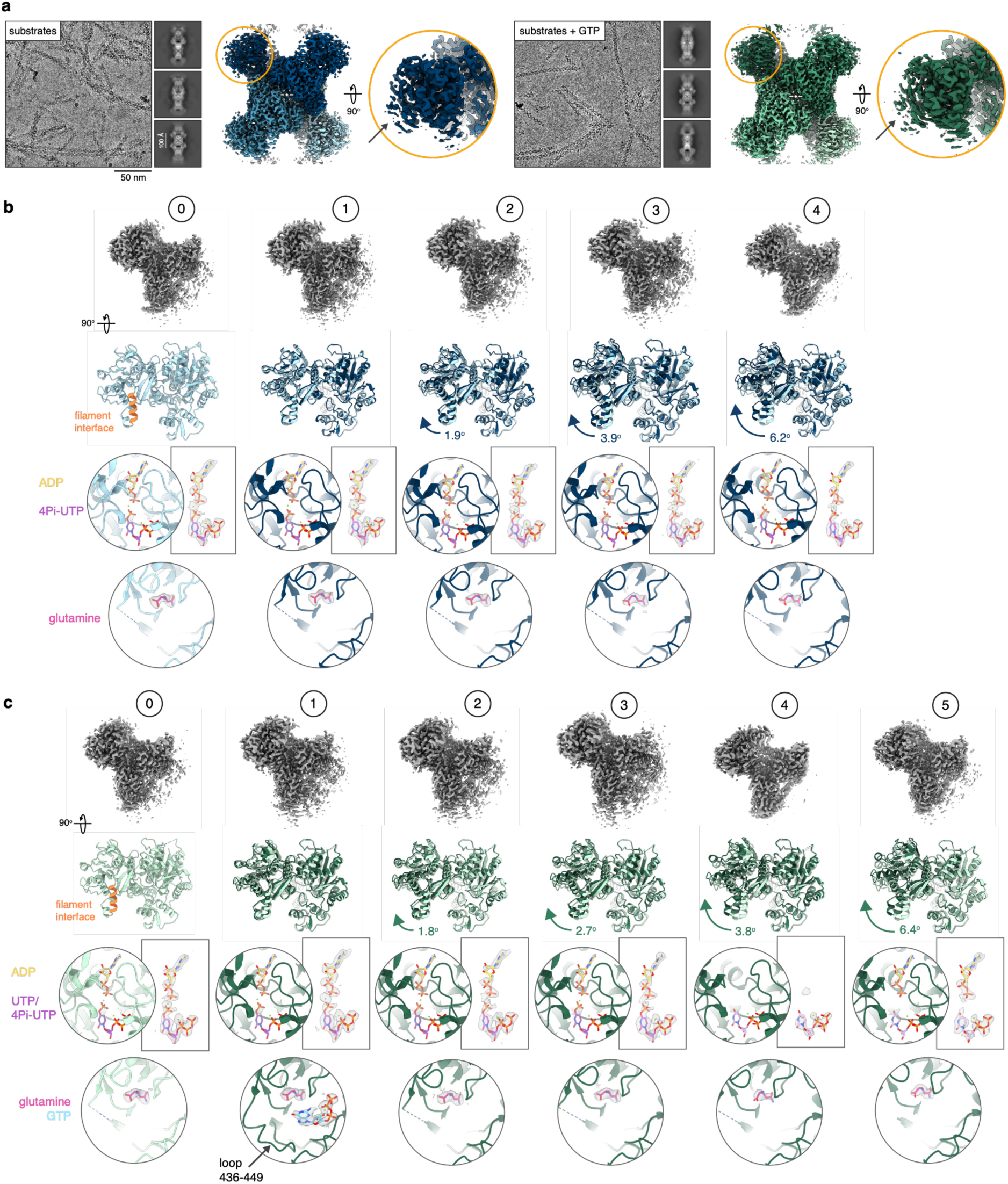
Motions in CTPS1 monomers with and without activator GTP. **a**, Representative cryoEM micrographs, 2D class averages, and consensus D2-symmetric reconstructions of CTPS1 in the presence of substrates or substrates and allosteric activator GTP. Insets highlight poorly resolved regions of the glutaminase domains (indicated by arrows). **b,c,** Local refinements of monomer classes following symmetry expansion and 3D classification for datasets with substrates **(b)** or substrates and GTP **(c)**. Associated atomic models are shown below, aligned on amidoligase domains to class 0 (lighter shade for comparison), with arrows indicating glutaminase domain rotation relative to class 0. The position of the primary filament interface is indicated on the class 0 atomic models. Insets show isolated density for ligands at the amidoligase and glutaminase domain active sites. Representative classes 0a,1b, 2d, 3 and 4 from Supplementary Fig. 1 are shown for classes 0-4 in **(b)** and classes 0,1b, 2, 3b, 4 and 5 from Supplementary Fig. 2 are shown for classes 0-5 in **(c)**.

To understand the conformational changes associated with this motion, for each dataset we performed D2 symmetry expansion, 3D classification, and local refinement of CTPS1 monomers (Fig. 2, Supplementary Figs. 1 and 2). The masked used for local refinement encompassed a complete monomer, and portions of adjoining monomers forming a complete active site. These structures have substantially better-resolved glutaminase domains, which are rotated to varying degrees towards or away from the amidoligase domains across the different classes (Fig. 2b,c, Supplementary Figs. 1 and 2). Motion of the glutaminase domains along this trajectory was anticipated, as this was seen in 3D variability analysis of *M. tuberculosis* CTPS filaments bound to UTP and ATP^21^ as well as *Drosophila melanogaster* CTPS visualized during active turnover^13,14^, and can be interpolated between various structures of CTPS bound to substrates versus products. For subsequent analysis, we considered classes exhibiting similar degrees of glutaminase domain rotation and ligand occupancy as members of a shared class (Fig. 2, Supplementary Figs. 1 and 2).

The structures determined in the absence of GTP reveal that the enzyme undergoes substantial motion even when little or no catalytic activity is occurring, while the amidoligase domain active sites were best modelled by the 4Pi-UTP intermediate and ADP, regardless of the glutaminase domain position (Fig. 2b, Supplementary Fig. 1). In the presence of GTP we observed classes with similar degrees of glutaminase domain rotation, but with additional states: classes 4 and 5 exhibited outwardly rotated glutaminase domains, with less well-resolved ligand density in the amidoligase active sites (Fig. 2c, Supplementary Fig. 2). Given these states are specifically associated with catalysis, and have open, accessible active sites, we suspect they reflect product release and/or substrate exchange steps in the catalytic cycle. GTP binding was transient, occurring only in a subset of classes where the glutaminase domains were inwardly rotated and the active sites were closed around 4Pi-UTP and ADP (Fig. 2c, class 1). This same conformation is also observed in the absence of GTP (Supplementary Fig. 4a,b), suggesting that CTPS1 samples this conformation independent of catalysis, which GTP then selectively binds to promote glutamine hydrolysis, ammonia transfer to the amidoligase domain, and ultimately CTP formation. Loop 440-448 became ordered to stabilize GTP-binding and was only resolved in the GTP-bound structures (Fig. 2c, Supplementary Fig. 4c). This loop adopted the same conformation previously observed in structures of *Drosophila melanogaster* CTPS bound to 4Pi-UTP, ADP, GTP, and glutamine or the glutamine analogue inhibitor 6-Diazo-5-oxo-L-norleucine (DON)^8,13^, despite primary sequence differences in this loop between the human and *Drosophila* isoforms (Supplementary Fig. 4d). One notable difference occurs at Leu107, which is oriented towards GTP in the DON-bound Drosophila structure, but away from GTP in the CTPS1 structures (though weak density in the CTPS1 structure suggests the former orientation may also be partially occupied). DON binds covalently to the glutaminase domain active site cysteine, mimicking the native glutaminyl-enzyme complex, suggesting the GTP-oriented Leu107 pose is specifically associated with this complex, and may be poorly resolved in our structures because this intermediate is comparatively rare. The glutamine pocket was occupied in all classes, for both the GTP and no-GTP datasets, though resolution was not sufficient to specifically assign a covalent intermediate to any state (Fig. 2b,c and Supplementary Figs. 1 and 2).

### Tetramers cooperatively switch to the CTP-bound conformation

We next sought to test for cooperativity among the subunits of the CTPS1 tetramer. We reasoned that cooperative conformational changes should produce non-random co-occurrence of classes within tetramers. To identify enriched tetramer states, we generated a null distribution by randomly reassigning monomers from each observed dataset to null tetramers, preserving overall class frequencies, and compared the frequency of each tetramer state in the observed versus null data. We quantified enrichment as a function of the number of subunits occupying a given class within tetramers and also examined pairwise enrichment across each of the three dimer interfaces (X, Y, Z), testing whether specific classes are preferentially coupled at specific interfaces (Fig. 3a,b). Tetramers from the active turnover dataset showed stronger enrichment of tetramers with like-class subunits than those from the no-GTP dataset (Fig. 3a). Class 5— where the glutaminase domains are outwardly-rotated—showed the strongest self-association; tetramers composed entirely of class-5 monomers were enriched roughly 30-fold over the null, and this was reflected in enriched coupling of class 5 to itself across all three dimer types.

**Figure 3:**
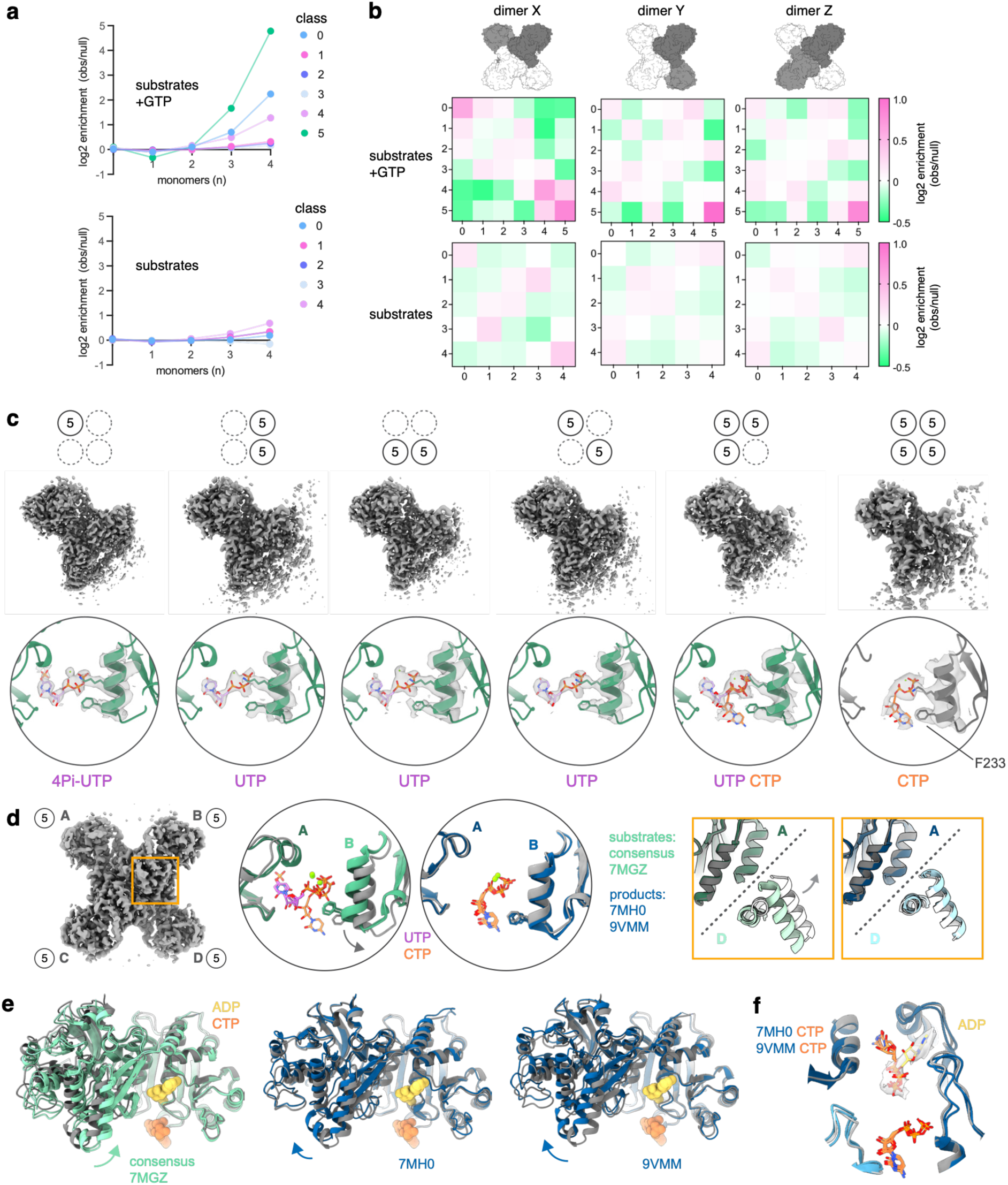
CTPS1 tetramers cooperatively switch to the inhibited conformation. **a**, Enrichment (log2 observed/null) of tetramers containing *n* monomers of the same class, plotted for each class in the datasets with and without GTP. **b,** Pairwise enrichment (log2 observed/null) of class combinations across each of the three dimer interfaces (X, Y, Z) in the datasets with and without GTP. **c,** Local refinements of monomers from tetramers containing 1-4 subunits in class 5. The positions occupied by class 5 are indicated above each structure, for a tetramer oriented as in panel **b**. **d,** Local refinement of a complete tetramer where all four monomers are in class 5. Circular insets show comparison of atomic models from the class 5 tetramer (grey) with existing structures of CTPS1 in the substrate (PDB 7MGZ, consensus substrates plus GTP structure; green) or product (PDB 7MH0, PDB 9VMM; blue) conformations. Square insets show comparison of the tetramer interfaces between the same structures. Chains A-D are labeled. **e,** Comparison of the monomer conformation from the class 5 tetramer (grey) with the same structures as in **(d)**. Structures are aligned on the amidoligase domain, and arrows indicate rotation of the glutaminase domain. ADP and CTP from the class 5 tetramer are shown. **f,** Comparison of ligand binding in the ADP/CTP site between the class 5 tetramer (grey) and product-bound CTPS1 structures (blue). Isolated density for the ligand resembling ADP in the class 5 tetramer is shown.

Across the dimer X interface, class 5 showed enriched coupling to class 4, where the glutaminase domains similarly exhibit outward rotation (Fig. 3b). Although this analysis cannot by itself establish a mechanism for cooperativity, it identified class 5 as a candidate for structural investigation.

To examine the structural basis of class 5 enrichment, we performed local refinement of class 5 monomers, grouped by whether their parent tetramer contained one, two, three, or four class 5 monomers (as assigned during 3D classification) (Fig. 3c, Supplementary Fig. 5a). Tetramers with one class 5 monomer showed density consistent with the 4Pi-UTP intermediate, and tetramers with two class 5 monomers showed density resembling UTP, regardless of which two monomers occupied class 5 among the three possible dimer interfaces. When 3 monomers occupied class 5, we observed density consistent with mixed occupancy by UTP and CTP, which are readily distinguished by “up” or “down” orientations of the nucleotide base, respectively. With all four monomers in class 5, the density revealed a down-facing nucleotide base, indicating CTP was bound at all four sites. In the map where all four monomers are in class 5, the helix containing F233 is well resolved and rotated downward toward the CTP base, as in existing CTP-bound, inhibited structures of CTPS (Fig. 3c). We therefore considered that tetramers bound to CTP in our active turnover dataset could reflect rare events where CTPS1 has adopted the inhibited conformation (which presumably would become more frequent as CTP concentrations increase during catalysis). To test this, we performed local refinement of full tetramers composed entirely of class 5 monomers, which indeed produced tetramers in the inhibited conformation, where downward rotation of the F233 helix results in an overall compression of the tetramer interface (Fig. 3d). Together, these data reveal that CTPS1 tetramers cooperatively populate the inhibited conformation when all four sites are simultaneously occupied by CTP.

CTP-bound tetramers from the turnover dataset exhibited less extreme outward rotation of the glutaminase domains compared with existing CTP-bound CTPS1 structures (Fig. 3e). These existing structures also contain CTP bound at a second site, which overlaps with the ATP-binding pocket, but is easily identifiable due to reorientation of the cytidine base compared with the adenine base (Fig. 3f). By contrast, CTP-bound structures from the turnover dataset exhibited density consistent with ADP/ATP binding at this site (Fig. 3f). Because prior CTP-bound structures were determined at millimolar CTP concentrations^5,22^, we speculate that this second site may bind CTP with lower affinity, and that its occupancy at the interface between the glutaminase and amidoligase domains could promote the more extreme glutaminase domain rotation observed in those structures, though the precise structural mechanism is unclear.

### Conformational changes propagate along filaments

To investigate whether cooperativity also transmits along CTPS1 filaments, we performed a similar analysis on the groups of four monomers spanning a filament interface. These ‘interface tetramers’ comprise dimer X (which corresponds to the same intra-tetramer interface examined above), dimers forming the primary H355-containing filament interface, and dimers where the glutaminase-amidoligase linkers of adjacent subunits form a secondary, less-characterized filament contact (Fig. 4). Because we picked particles and processed data with standard single-particle methods, rather than helical processing tools, we used 2D coordinates and 3D poses assigned during refinement to determine which monomers in each dataset were associated across the different types of filament interfaces (see Materials and Methods). Similar to the tetramer analysis above, more cooperativity was observed in the dataset with GTP (Fig. 4a). However, in addition to class 5, classes 0 and 4 also exhibited enriched self-association in interface tetramers. As expected, enrichment patterns at dimer X closely resembled those observed in the original tetramer analysis (Fig. 4b). Across the H355 interface, classes with inwardly versus outwardly rotated glutaminase domains tended to self-associate, consistent with our previous model whereby glutaminase domains in CTPS2 “track” the motions of their filament neighbor (Fig. 4b). To confirm this model structurally, we performed local refinements of H355 interfaces formed by pairs of monomers from the same class and indeed found that the H355 interface remains intact across a range of glutaminase domain rotations (Fig. 4c, Supplementary Fig. 5b, Supplementary Movie 1). Importantly, the self-association of classes across this interface is enriched but not absolute, and we found that H355 interfaces could still form between monomers from outwardly- and inwardly rotated classes (Fig. 4c). Given the multiple degrees of freedom in the CTPS1 tetramer, compensatory conformational changes in other regions of the tetramer likely allow filament interfaces to be preserved despite mismatches in the degree of glutaminase domain rotation.

**Figure 4:**
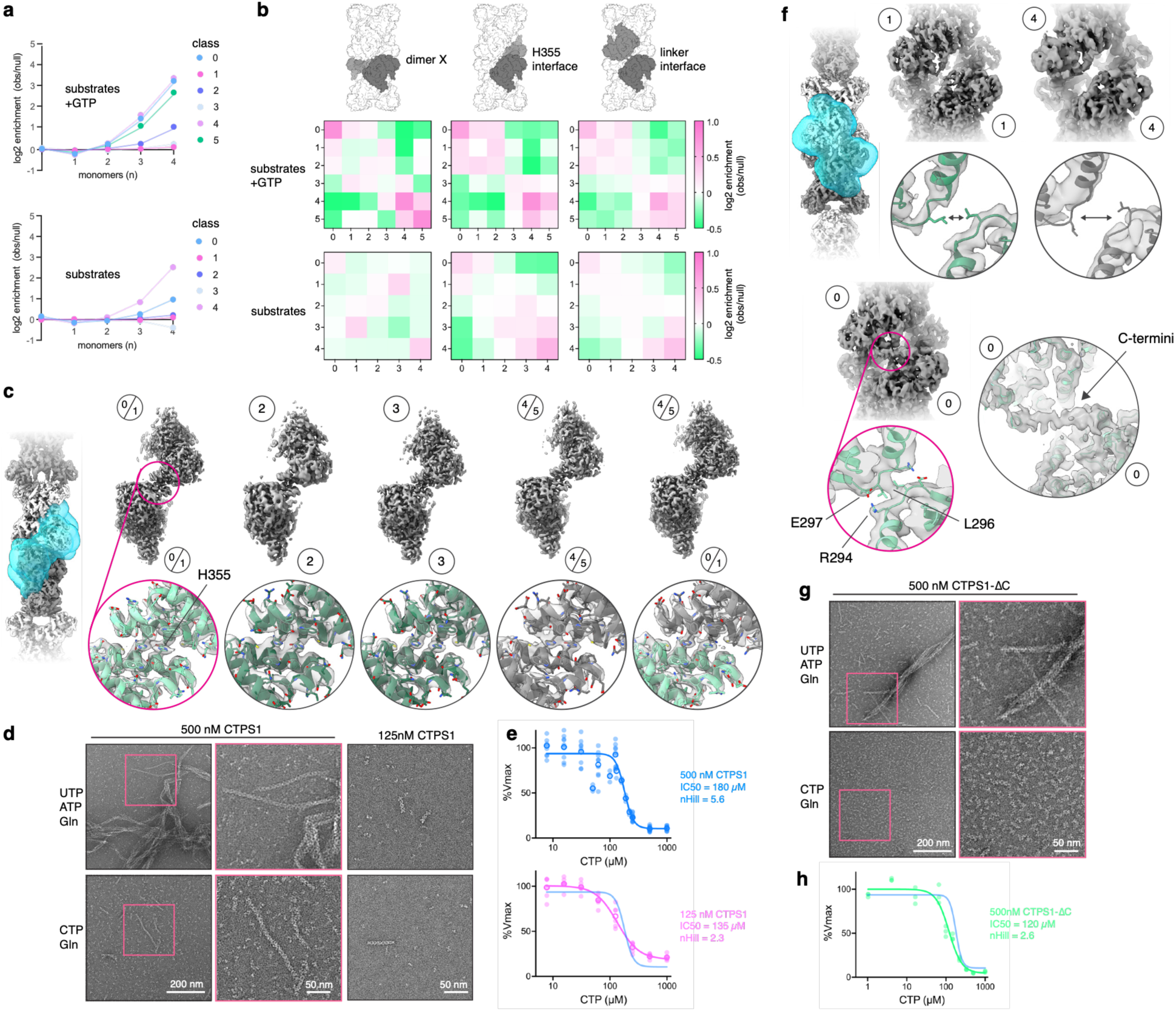
Conformational changes are transmitted along CTPS1 filaments. **a**, Enrichment (log2 observed/null) of interface tetramers containing *n* monomers of the same class, plotted for each class in the datasets with and without GTP. **b,** Pairwise enrichment (log2 observed/null) of class combinations across dimer interface X and the H355 and linker filament interfaces. **c,** Local refinement of the H355 interface formed by various combinations of classes, indicated in circles (two numbers indicates particles from two classes were included in the reconstruction). Insets show expanded views of the interfaces. Transparent blue density shows the mask used for local refinement. **d,** Negative stain EM images of CTPS1 at 500 nM or 125 nM concentration in the presence of UTP, ATP and glutamine or CTP and glutamine. Expanded views are shown for areas in pink boxes. **e,** CTP inhibition curves for CTPS1 at 500 nM and 125 nM concentration, with IC_50_ and hill coefficient values. The fit curve for the 500 nM condition is overlaid on the 125 nM condition for comparison. Data are individual data points (small circles) and means (large circles) for n=6 replicates for 125 nM condition and n=9 replicates for 500 nM condition (n=12 for 250 µM and 500 µM CTP, n=3 for 130-220 µM and 50-100 µM CTP). **f,** Local refinement of the linker interference for various combinations of classes. Insets show expanded views of the interface region, with possible interacting residues highlighted for class 0. An additional inset shows the C-terminal interface for class 0. Transparent blue density shows the mask used for local refinement. **g,** Negative stain EM images of CTPS1-ΔC at 500 nM in the presence of UTP, ATP and glutamine or CTP and glutamine. Expanded views are shown for areas in pink boxes. **h,** CTP inhibition curves for CTPS1-ΔC at 500 nM concentration, with IC_50_ and hill coefficient values. The fit curve for the 500 nM wild-type condition is overlaid for comparison. Data are individual data points for n=3 replicates.

Together, these structures revealed that CTPS1 conformational changes are cooperative both within tetramers and across filament interfaces. We therefore considered that CTPS1 filament assembly could promote a highly cooperative, switch-like response to CTP inhibition, as previously observed with CTPS2 filaments. To test this hypothesis, we first performed negative stain electron microscopy of CTPS1 under substrate (UTP, ATP, glutamine) and product (CTP, glutamine) conditions. CTPS1 formed long, abundant filaments in the presence of substrates, and shorter, less abundant filaments in the presence of CTP (Fig. 4d). Notably, product-bound filaments were more readily observed here than in our previous work, likely reflecting differences in protein preparation leading to more robust overall filament assembly: our earlier studies used CTPS1 purified from yeast, requiring micromolar CTPS1 concentrations to observe robust filament formation^11,12^ whereas in this present study CTPS1 purified from mammalian Expi293F cells formed filaments at substantially lower concentrations. To test whether filament length correlates with cooperativity, we compared CTP dose-response curves for CTPS1 at 500 nM and 125 nM protein concentrations. At 500 nM CTPS1, where filaments are abundant, CTP inhibition was highly cooperative (n_Hill_ = 5.6, IC_50_ = 180 μM). Diluting CTPS1 to 125 nM, where fewer, shorter filaments were observed, substantially reduced cooperativity (n_Hill_ = 2.3, IC_50_ = 135 μM) (Fig. 4e). This behavior parallels our previous findings with CTPS2, where cooperative conformational changes within filaments produce an ultrasensitive response to CTP. Here, CTPS1 achieves this same switch-like behavior despite its reduced sensitivity to CTP feedback inhibition, consistent with a model in which CTPS1 and CTPS2 employ a shared cooperative switching mechanism tuned to distinct CTP concentrations appropriate to their respective physiological roles.

To examine the structure of the second filament interface, we performed local refinements of monomer pairs self-associated across the putative linker-linker contact (Fig. 4f, Supplementary Fig. 5c). When both monomers across this interface occupy class 4, the linkers are too far apart to interact (Fig. 4f). However, when both monomers occupy class 0—where glutaminase domains are more inwardly rotated and active sites are occupied by ADP and 4Pi-UTP intermediate—the opposing linkers come within range and form an additional contact (Fig. 4f). Although the resolution of this structure was too low to precisely assign rotamer positions, placement of the backbone suggested that the linker-linker contact is formed by symmetric R294-E297 and L296-L296 interactions between opposing monomers.

The class 0 structure also exhibited stronger density at the C-terminus, which was too poorly resolved to facilitate building of an atomic model, but bridged across the linker-linker interface (Fig. 4f), as observed in an existing lower-resolution UTP and ATP-bound CTPS1 filament structure^12^. We also refined various other combinations of classes across the linker interface. Although C-terminal density was weaker than in class 0, density bridging the interface became apparent when these maps were low-pass filtered to 10 Å, suggesting that the C-terminus forms a poorly ordered contact across a range of conformational states (Supplementary Fig. 6a). The CTPS1 C-terminus is a site of regulatory phosphorylation, which down-regulates enzymatic activity ^23^. Consistently, deletion of C-terminal residues 559-591 (CTPS1-ΔC) increased activity, as observed in a previous study^17^, with little effect on UTP kinetics compared to the wild-type enzyme (Supplementary Fig. 6b,c). By negative stain EM, CTPS1-ΔC exhibited reduced filament formation, with the effect most pronounced under CTP conditions (Fig. 4g), consistent with our previous observation that polymerization of yeast-purified CTPS1-ΔC was greatly reduced^11^. Further, CTPS1-ΔC showed reduced cooperativity for CTP inhibition: at 500 nM protein concentration, its dose-response resembled that of wild-type CTPS1 at 125 nM (n_Hill_ = 2.6, IC_50_ = 120 μM) (Fig. 4h). Together, these results suggest that the C-terminal contact helps stabilize filaments and thereby supports cooperative inhibition by CTP. However, the C-terminus is poorly ordered in our maps, indicating it likely samples multiple conformations, and its regulatory role is probably complex: our preparations may contain a mixture of phosphorylation states, and multisite phosphorylation of this region may further modulate both activity and filament stability.

## DISCUSSION

CryoEM has been used to visualize a number of enzymes undergoing active catalysis, including PRPS1^24^, IMPDH2^25^, glutamine synthetase^26^, nitrogenase^27^ and pyruvate carboxylase^28^, in addition to recent studies with *Drosophila* CTPS^13,14^. The cryoEM data processing strategy applied here provides a useful means of identifying potentially rare, cooperative states, and has general utility in similar oligomers where individual subunits undergo motion or have different ligand occupancies. A similar approach was previously used to visualize conformational changes and allostery in TRP channels upon binding various combinations of pre-defined ligands^29,30^. Notably, the CTP-bound tetramers observed in this study represent only 0.5% of the total dataset and would require an impractically large number of classes to capture by standard 3D classification of tetramers, where ten classes across four possible positions in each tetramer yields thousands of possible states.

However, our approach has important limitations. The number of classes used during 3D classification is somewhat arbitrary, in this case intended to capture substates with varying degrees of glutaminase domain rotation. Because this rotation is likely continuous, class occupancies remain blurry, all possible substates cannot be captured in a limited number of classes, and one must exercise caution in interpreting occupancy as a direct readout of the fraction of time CTPS1 spends in each state. The same caveat extends to interpreting the precise frequencies with which classes associate with one another across different monomer positions. Further, although our samples were vitrified during active catalytic turnover, we cannot formally order the resulting structures along a reaction trajectory. It is reasonable to infer that the observed range of glutaminase domain rotations reflects sequential steps in a catalytic cycle, proceeding from smaller to larger rotation, but this ordering has not been directly demonstrated. Rather, the utility of this approach lies in using co-occurrence and self-association of classes within oligomers to identify specific combinations of interest, which can then be used to isolate subpopulations of particles for further refinement. This strategy can produce meaningful structural insight despite imperfect precision of the initial classification, as demonstrated here with the identification of rare, cooperative transitions to an inhibited conformation.

The highly cooperative regulation observed in CTPS1 and CTPS2 filaments derives from their particular filament architecture. The fixed glutaminase domain filament interface forces monomers to track the movements of their filament neighbors, allowing conformational states to be transmitted along the length of the filament. This architecture also accommodates the motions associated with catalysis, such that filaments retain enzymatic activity. This contrasts with yeast CTPS filaments: although they form in the presence of both substrates and products, their distinct architecture restricts conformational changes, keeping the enzyme in a low activity state^10^. *M. tuberculosis* CTPS filaments assemble via entirely different contacts in the linker and amidoligase domains, allowing individual glutaminase domains to rotate independently of their neighbors. As a result, CTP-induced transition to the inactive conformation is not transmitted along the filament, but instead destabilizes the filament interface, promoting disassembly. *M. tuberculosis* CTPS filaments therefore resist feedback inhibition by CTP, but do not exhibit highly cooperative regulation^21^.

While CTPS1 and CTPS2 both exhibit a switch-like response to CTP, CTPS1 is inhibited at a CTP concentration roughly 8-fold higher than for CTPS2^5^. This likely reflects a shared requirement to maintain CTP concentrations within defined physiological ranges, with CTPS2 maintaining lower CTP concentrations in resting cells and CTPS1 enabling expansion of CTP pools during lymphocyte proliferation. CTP is normally the least abundant of the four ribonucleotides^31^, and precise control over nucleotide biosynthesis is thought to be important for genomic integrity, as imbalances in nucleotide pools have been linked to increased mutagenesis, heightened sensitivity to DNA-damaging agents, and multidrug resistance^31–33^.

The ultrasensitive response of CTPS1 and CTPS2 filaments to CTP could allow cells to rapidly halt CTP production once a set concentration is reached, preventing CTP overproduction independent of the enzyme’s underlying catalytic rate. Why the two isoforms have different affinities for CTP remains unclear, and analysis of CTPS2 during catalysis could reveal whether differences in conformational dynamics contribute. Given the essential role of CTPS1 in the immune response, whether CTPS1 forms filaments in lymphocytes, and what role they might play in proliferation, invites further investigation. Comparing the motions of CTPS1 and CTPS2 bound to ATP-competitive inhibitors, including the clinical-stage compound dencatistat, could also test whether conformational dynamics contribute to their selectivity for CTPS1^5^.

## METHODS

### Protein purification

Recombinant human Flag-8His-TEV-CTPS1 (N-terminal tag) was expressed from plasmid pCDNA3.1 transfected into Expi293F cells (Gibco A14528) grown in Expi293 Expression Medium (Gibco). Cells were harvested by centrifugation at 400 x g at 4°C and pellets were stored at −80°C prior to purification. For protein purification, all steps were carried out at 4°C. Cells were resuspended in lysis buffer (50 mM Tris-HCl, 200 mM NaCl, 10% glycerol, 10 mM imidazole, 0.1% Triton X-100, pH 8.0) and incubated on ice for 20 minutes. Lysates were clarified by centrifugation at 33,746 x g using a Thermo Scientific Fiberlite F14-14 × 50cy rotor, then applied to a 5 mL HisTrap FF Crude column (GE) on an ÄKTA start chromatography system (GE) pre-equilibrated in lysis buffer. The column was washed with wash buffer (20 mM Tris-HCl, 500 mM NaCl, 10% glycerol, 80 mM imidazole, 5 mM ATP, 10 mM MgCl_2_, pH 7.9), followed by wash buffer without ATP and MgCl_2_, then eluted with elution buffer (20 mM Tris-HCl, 500 mM NaCl, 10% glycerol, 250 mM imidazole, pH 7.5). Eluted protein was dialyzed into storage buffer ( 20 mM Tris-HCl, 500 mM NaCl, 10% glycerol, 1 mM DTT pH 7.5) using Snakeskin 10 kDa MWCO dialysis tubing (Thermo Scientific). Dialyzed protein was concentrated using a 10 kDa MWCO Amicon ultra centrifugal filter at 4,000g, further purified by size-exclusion chromatography with a Superose 6 increase 10/300 GL column on an ÄKTA pure chromatography system (GE), then concentrated again as above. CTPS1 purity was assessed by Sodium Dodecyl Sulfate–Polyacrylamide Gel Electrophoresis (SDS-PAGE) using Mini-PROTEAN TGX Stain-Free Precast Gels (Bio-Rad) followed by imaging on a Gel Doc EZ Imager (Bio-Rad). CTPS1 mutants were generated using the Q5 site-directed mutagenesis kit (New England Biolabs) and purified as described above.

### CryoEM sample preparation and data collection

To prepare samples for cryoEM, 2X stocks of CTPS1 and UTP, ATP, GTP, glutamine, and MgCl_2_ were combined, applied and blotted four times successively to glow-discharged CFLAT 2/2 holey-carbon grids (Protochips), then plunged into liquid ethane using a Vitrobot (ThermoFisher). The time between combining CTPS1 with substrates and vitrification in liquid ethane was approximately 1 minute. Final concentrations were 5 µM CTPS1, 1 mM UTP, 1 mM ATP, 5 mM glutamine, and 10 mM MgCl_2_ in 20 mM Tris-HCl, 100 mM NaCl, 0.5 mM DTT, pH 7.5, with or without 250 µM GTP. CryoEM data was collected on a Titan Krios (ThermoFisher) operating at 300 kV and equipped with a K3 direct detection camera (Gatan Inc.), as well as a Quantum Gatan Imaging Filter energy filter (Gatan Inc.) operating in zero-loss mode with a 20-eV slit width. Movies were acquired in counting mode at 105,000X magnification with a pixel size of 0.843 Å with 99 frames and a total dose of 40 electrons/Å^2^. SerialEM^34^ software was used to automate data collection.

### CryoEM data processing and model building

Data processing was performed in cryoSPARC and cryoSPARC Live^35^. Workflows for the datasets with and without GTP are summarized in Supplementary Figures 1 and 2. Movies were aligned and dose-weighted using patch motion correction and CTF parameters were estimated using patch CTF. Particles were initially picked using the blob picker, and used to generate initial 2D classes, which were then used as templates for subsequent particle picking. Particles were then subjected to 4 rounds of 2D classification, and particles from high-quality 2D classes were selected for 3D homogenous refinement with D2 symmetry imposed, yielding a consensus structure. Refined particles were expanded according to D2 symmetry, producing a stack of all monomers, which were then subjected to 3D classification at 6Å resolution with focus mask encompassing a single monomer and a solvent mask encompassing the entire filament. Local refinement with a monomer mask was then performed for each class. Local refinements with masks encompassing tetramers, as well as monomers associated across filament interfaces, were performed with particular subsets of particles (see below). Atomic models were refined into the D2 consensus structures using ISOLDE^36^, using PDB 7MGZ as a starting model. Adaptive distance restraints were imposed within the glutaminase domains, restraining them to their initial geometries. Ligands were also refined in ISOLDE. Real space refinement was then performed in Phenix^37,38^, with grid searches, Ramachandran restraints, and rotamer restraints disabled, and with starting model restraints enabled, allowing bond lengths and angles to relax. To build models into maps from local refinements, maps were first low-pass filtered to 5Å resolution. The individual glutaminase and amidoligase domains from complete tetramers (for monomer local refinements) or pairs of tetramers (for filament interface local refinements) were fit as rigid bodies into the 5Å maps using Phenix. The models were then refined into the original high-resolution maps by real-space refinement in Phenix, with regions of the model outside of the mask used during local refinement restrained to their initial coordinates—to prevent atoms inside of the mask from drifting into unoccupied density—then removed following refinement. Ligands were substituted and models manually adjusted as required using ISOLDE. Density modification was performed using ResolveCryoem^39^ in Phenix for the GTP-bound structures. CryoEM collection, refinement and validation statistics are summarized in Supplementary Tables 1-3.

### Negative stain EM

To prepare samples for negative stain electron microscopy, protein was applied to glow-discharged, carbon-coated grids and stained with 0.7% uranyl formate. Samples were imaged using a Tecnai G2 Spirit (FEI co.) operating at 120 kV. Images were acquired at 67,000X magnification on a US4000 4k × 4k CCD camera (Gatan, Inc.).

### Class enrichment analysis

Dataframes were generated from cryoSPARC .cs files, containing tetramers and the class assignments of their four monomers following symmetry-expansion and 3D classification, in addition to particle coordinates and 3D alignments. Each tetramer type therefore had a description (a, b, c, d) where a-d are class assignments for the four monomers. To account for D2 symmetrically equivalent tetramer descriptions, we generated copies (a, b, c, d), (b, a, d, c), (d, c, b, a), and (c, d, a, b), reflecting the identity tetramer and rotations around the three two-fold symmetry axes. The lexicographically smallest description was selected as the canonical tetramer description. To identify tetramer states in which class assignments were non-random, we generated a null distribution by randomly re-assigning monomers from each observed dataset to null tetramers, preserving overall class frequencies. Enrichment was then calculated as the ratio of observed frequency / null frequency. Under this null, the class of each monomer is independent of the other monomers in its tetramer, so enrichment of a tetramer state relative to the null indicates that subunit classes are correlated within tetramers. Enrichment analysis of “interface tetramers” (corresponding to the four monomers spanning a filament interface) was performed in the same manner. Because particles were picked using the blob and template pickers, rather than traced as helices, coordinates and 3D poses were used to identify which monomers were associated across filament interfaces: We calculated the Euclidean distance between all tetramers on each micrograph, and identified tetramers associated in filaments as those with exactly two neighbors within roughly one helical rise distance (within 110Å) and forming an angle of at least 170°. Tetramers with more than two connections, likely reflecting clumps or crossovers, were excluded. Because the four symmetry-equivalent poses of a D2 tetramer are indistinguishable during alignment, the relative orientation of neighboring tetramers is not defined by their assigned poses. To recover the original relative poses, for each pair of neighboring tetramers we applied ±60° rotations (corresponding the the approximate helical twist of CTPS1 filaments) about the helical axis to each of the four symmetry-equivalent poses of the second tetramer, giving eight candidate orientations. We compared each candidate to the pose of the first tetramer, where the correct pose of the second tetramer is the one that, after rotating by the helical twist, coincides with the pose of the first. A connection was retained only if exactly one candidate fell within 20° of the first tetramer’s pose, and pairs with no match or more than one match were discarded. The matching candidate therefore identifies which of the four symmetry-equivalent poses of the second tetramer is consistent with the filament, and the sign of its rotation gives the direction of the helical twist. Connection polarity was assigned by projecting the displacement vector between the two particles onto the first tetramer’s helical axis, as defined by its pose. From the polarity and the recovered pose of the second tetramer, we identified the two monomers of each tetramer facing the interface, and described each interface as (a, b, c, d), where a and b are monomers of the first tetramer, c and d are monomers of the second, and a–c and b–d are the two monomer pairs in contact across the H355 filament interface. To measure rotation of glutaminase domains, models from each dataset were superposed on class 0 using the amidoligase domain (residues 1–270), and the rotation of the glutaminase domain (residues 300–556) was calculated about a common axis determined by singular value decomposition.

### ADP-Glo enzyme assays

ADP-Glo enzyme assays (Promega) were performed in buffer containing 50 mM K-HEPES, 10 mM MgCl2, 5 mM KCl, 0.5 mM DTT, 0.01% F-127 pH 7.4 at room temperature in black or white, low-volume 384-well plates (Corning). Substrate and GTP kinetics were performed with 500 nM CTPS1 under the following conditions: UTP (3.9-2000 µM UTP, 1 mM ATP, 250 µM GTP, 500 µM glutamine), ATP (500 µM UTP, 7.8-1000 µM ATP, 250 µM GTP, 500 µM glutamine), glutamine (500 µM UTP, 500 µM ATP, 250 µM GTP, 3.9-1000 µM glutamine), GTP kinetics (500 µM UTP, 500 µM ATP, 0.76-5000 µM GTP, 500 µM glutamine). CTP inhibition assays were performed with 125 nM or 500 nM CTPS1, with 300 µM UTP, 400 µM ATP, 250 µM GTP, 500 µM glutamine, and 0-1000 µM CTP. CTPS1 was incubated with UTP, glutamine, and CTP for 10 minutes, then reactions were initiated by addition of ATP and GTP. Reactions were allowed to proceed for 20 minutes (500 nM CTPS1) or 120 minutes (125 nM CTPS1), terminated by addition of ADP-Glo reagent, then incubated for 45 min prior to addition of kinase detection reagent. After a 60 minute incubation with the detection reagent, luminescence was measured using a Varioskan LUX microplate reader (Thermo Scientific). Kinetic parameters were fit by 4 parameter logistic regression using GraphPad Prism software (v.10.1.1), solving for maximum rate (*V*_max_), minimum rate (*V*_min_), Hill coefficient (*n*_hill_), and half maximal inhibitory concentration (IC_50_), half maximal substrate concentration (S_0.5_), or half maximal effective concentration (EC_50_). For substrate kinetics with substrate concentration [S] and velocity *V*, the following equation was used: *V* = *V*_min_ + ([S]^*n*_hill_)*(*V*_max_-*V*_min_)/([S]^*n*_hill_ + S_0.5_^*n*_hill_). For activation by GTP, the same equation was used, with S_0.5_ substituted by EC_50_, and with only the data points up to the maximum observed velocity used for fitting. For inhibitor kinetics with inhibitor concentration [I] and velocity *V*, the following equation was used: *V* = *V*_min_ + (*V*_max_-*V*_min_)/(1 + (IC_50_/[I])^*n*_hill_). Where data are plotted as percent maximum rate, the following formula was used: 100*[(*V* - *V*_min_)/(*V*_max_ - *V*_min_)].

## DATA AVAILABILITY

Cryo-EM structures and atomic models have been deposited in the Electron Microscopy Data Bank (EMDB) and Protein Data Bank (PDB), respectively, with the following accession codes. CTPS1 with UTP, ATP, and glutamine: consensus (EMDB-79975, PDB 40CK), class 0 (EMDB-79784, PDB 39TM), class 1 (EMDB-79785, PDB 39TN), class 2 (EMDB-79787, PDB 39TQ), class 3 (EMDB-79788, PDB 39TR), and class 4 (EMDB-79789, PDB 39TV). CTPS1 with UTP, ATP, glutamine, and GTP: consensus (EMDB-79952, PDB 40BR), class 0 (EMDB-79778, PDB 39TF), class 1 (EMDB-79777, PDB 39TE), class 2 (EMDB-79779, PDB 39TG), class 3 (EMDB-79780, PDB 39TH), class 4 (EMDB-79781, PDB 39TI), class 5 (EMDB-79782, PDB 39TJ), CTP-bound tetramer (EMDB-79790, PDB 39TY), class 0/1–0/1 H355 interface (EMDB-79791, PDB 39UA), class 4/5–4/5 H355 interface (EMDB-79792, PDB 39UB), class 3–3 H355 interface (EMDB-79793, PDB 39UC), class 0/1–4/5 H355 interface (EMDB-79796, PDB 39UF), class 0–0 linker interface (EMDB-79797, PDB 39UG), and class 4–4 linker interface (EMDB-79899, PDB 39YR).

## ACKNOWLEDGEMENTS

We thank the Arnold and Mabel Beckman Cryo-EM Center at the University of Washington for the use of electron microscopes. This work was supported by NIH Grant R35 GM149542 to J.M.K.

## AUTHOR CONTRIBUTIONS

E.M.L. performed experiments and analyzed data. E.M.L. and J.M.K. prepared and edited the manuscript. J.M.K. supervised the work.

---

**Supplementary Figure 1:**
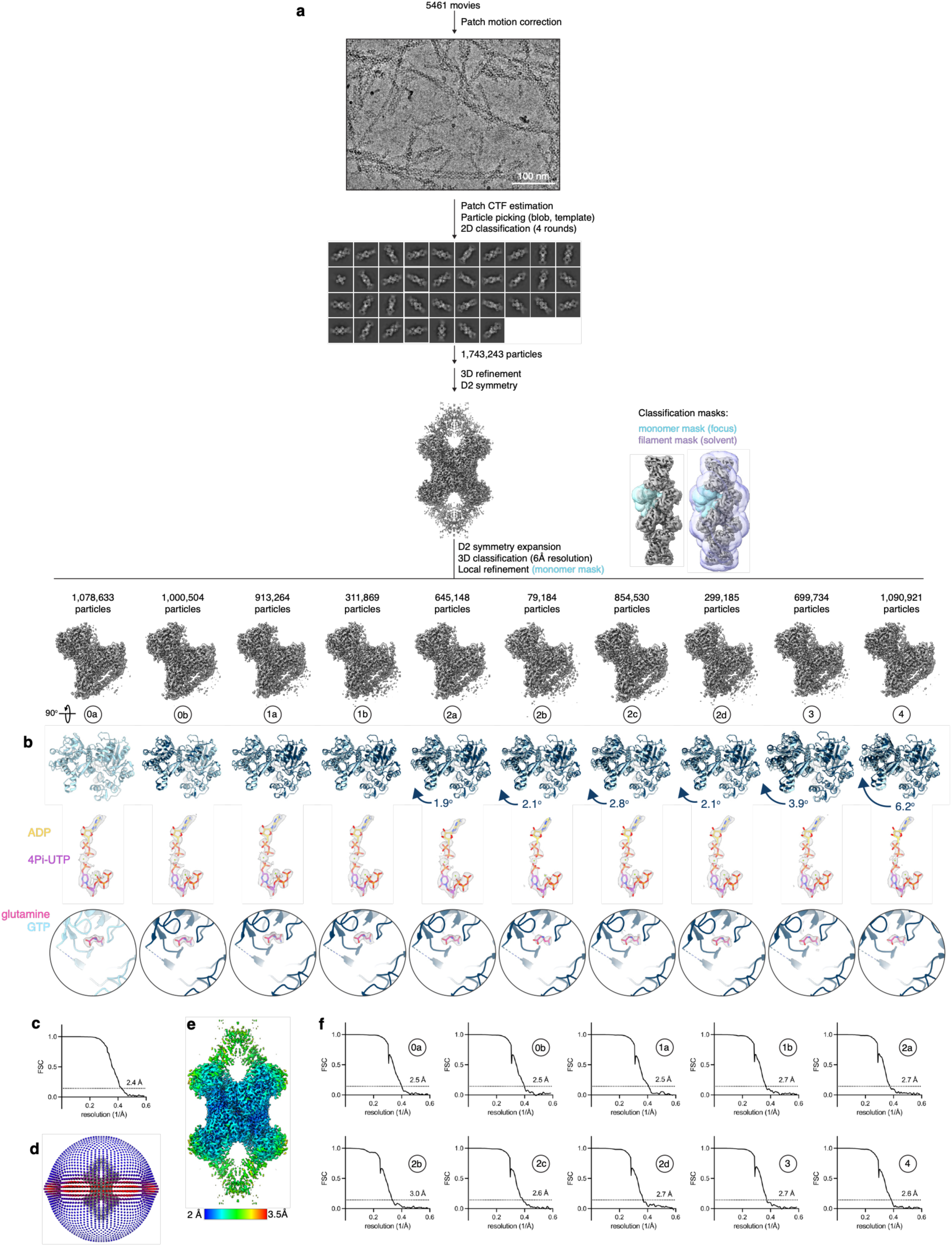
cryoEM processing workflow for CTPS1 in the presence of UTP, ATP and glutamine. **a**, Flowchart of cryoEM processing. **b,** Atomic models for monomers from each class. Each class is shown in dark blue, aligned on its amidoligase domain to class 0 (light blue) for comparison, with arrows indicating glutaminase domain rotation relative to class 0. Representative classes 0a,1b, 2d, 3 and 4 are shown for classes 0-4 in Figure 2b. Insets show the amidoligase and glutaminase domain active sites, with isolated density for ligands. **c-e,** FSC curve **(c)**, angular distribution plot **(d)**, and local resolution estimate **(e)** for the D2-symmetric consensus structure. **f,** FSC curves for each class. Resolution at FSC=0.143 is indicated on FSC plots.

**Supplementary Figure 2:**
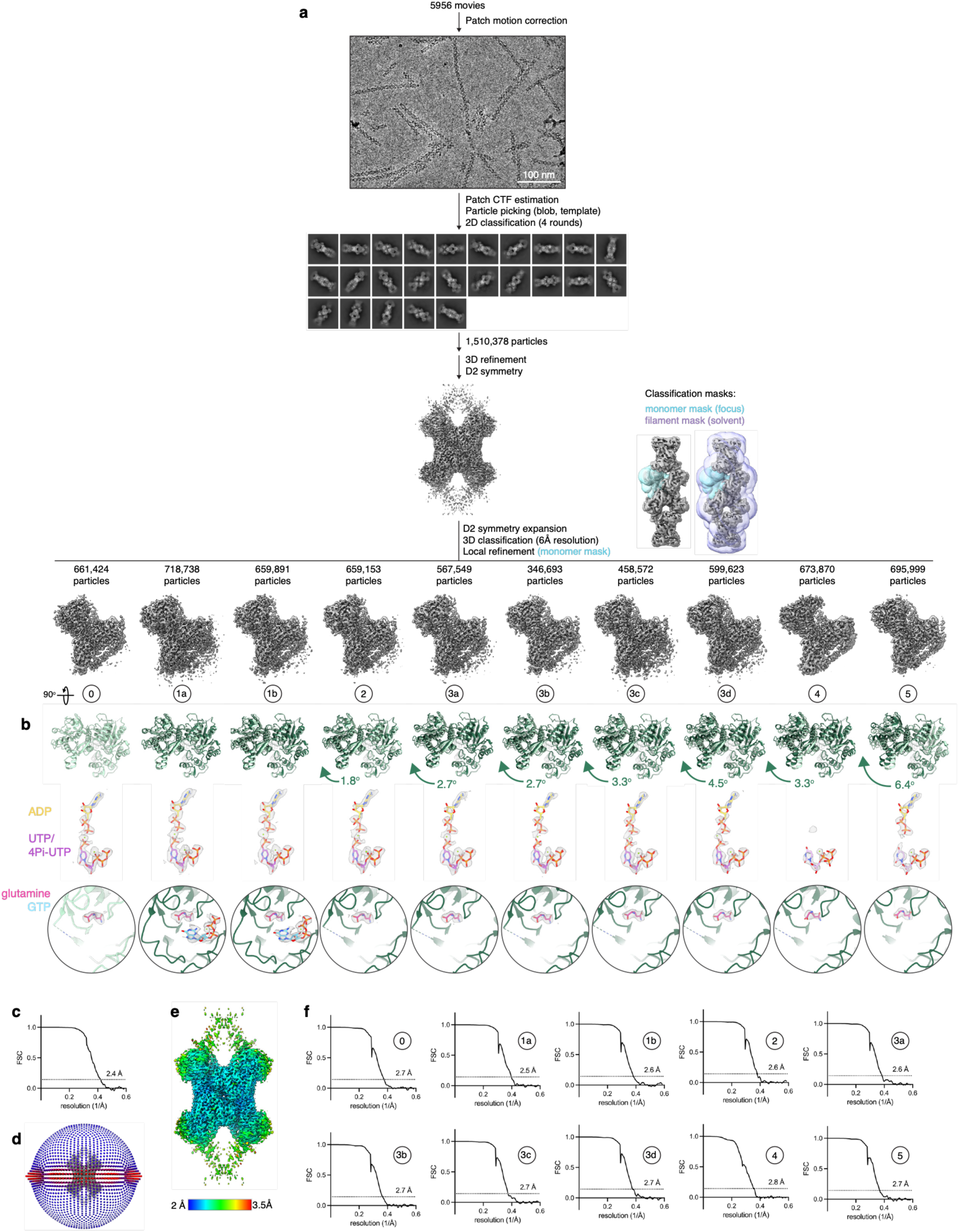
cryoEM processing workflow for CTPS1 in the presence of UTP, ATP, glutamine and GTP. **a**, Flowchart of cryoEM processing. **b,** Atomic models for monomers from each class. Each class is shown in dark green, aligned on its amidoligase domain to class 0 (light green) for comparison, with arrows indicating glutaminase domain rotation relative to class 0. Representative classes 0,1b, 2, 3b, 4 and 5 are shown for classes 0-5 in Figure 2c. Insets show the amidoligase and glutaminase domain active sites, with isolated density for ligands. **c-e,** FSC curve **(c)**, angular distribution plot **(d)**, and local resolution estimate **(e)** for the D2-symmetric consensus structure. **f,** FSC curves for each class. Resolution at FSC=0.143 is indicated on FSC plots.

**Supplementary Figure 3:**
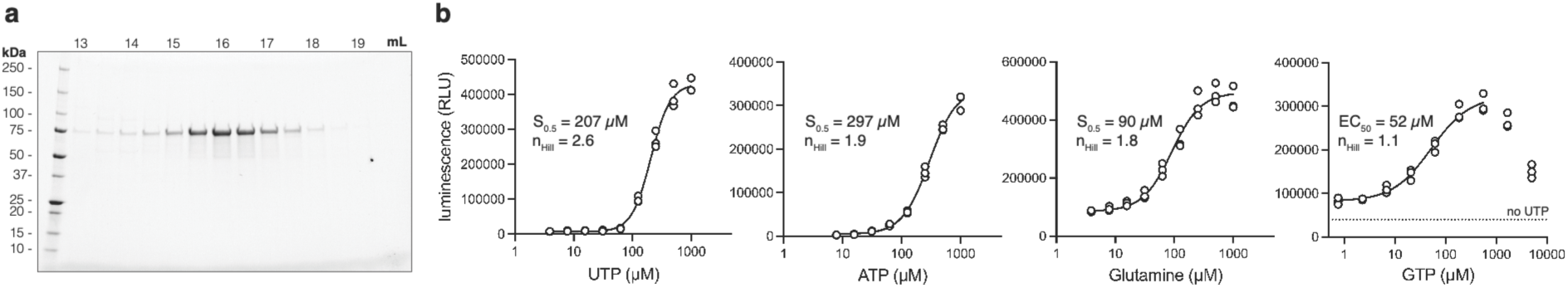
CTPS1 purification and enzyme kinetics. **a**, SDS-PAGE analysis of purified CTPS1 fractions from size-exclusion chromatography. Lane labels indicate the respective elution volumes in milliliters (mL). CTPS1 is the band near the 75 kDa standard in lane 1. **b,** CTPS1 kinetics curves for substrates UTP, ATP, and glutamine and activator GTP. Half-Maximal substrate concentrations (S_0.5_) or half-Maximal effective concentration (EC_50_) and hill coefficients (n_Hill_) are shown. The dashed line on the GTP plot indicates the luminescence signal observed for a negative control lacking UTP. Data are individual data points for n=3 replicates.

**Supplementary Figure 4:**
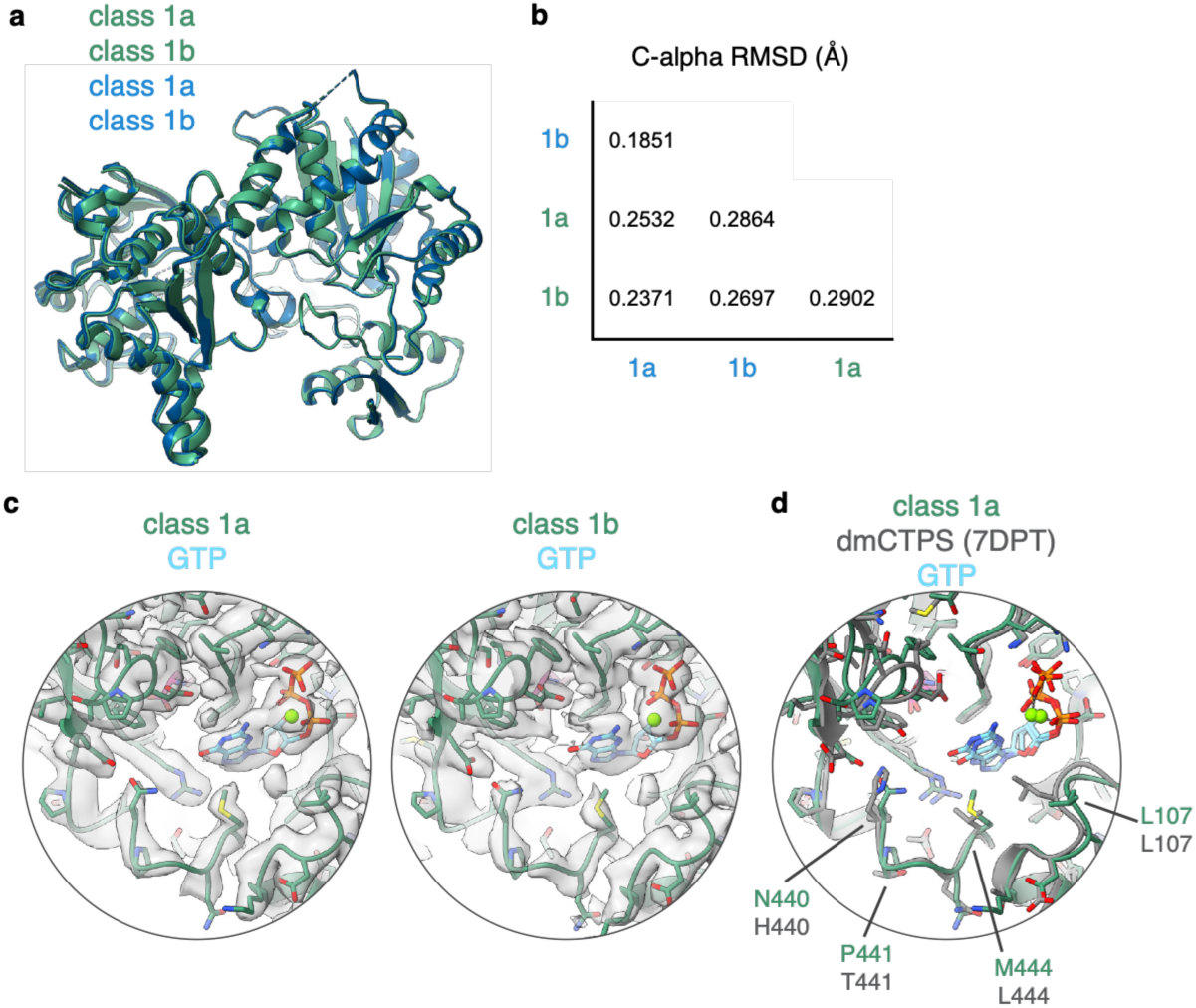
Structural details of the GTP-binding conformation of CTPS1. **a**, Class 1 structures from the datasets with GTP (green) and without GTP (blue) aligned on the amidoligase domains of chain A. **b,** Pairwise C-alpha RMSD values for the structures shown in **(a)**. Structures were aligned on the amidoligase domain of chain A and RMSD calculated between all alpha carbons. **c,** GTP binding pocket in classes 1a and 1b from the dataset with GTP, with the cryoEM map shown in grey. **d,** Comparison of loop 440-448 from human CTPS1 and *Drosophila* CTPS (PDB 7DPT) in the GTP-bound state. Residues that differ between the two species are indicated.

**Supplementary Figure 5:**
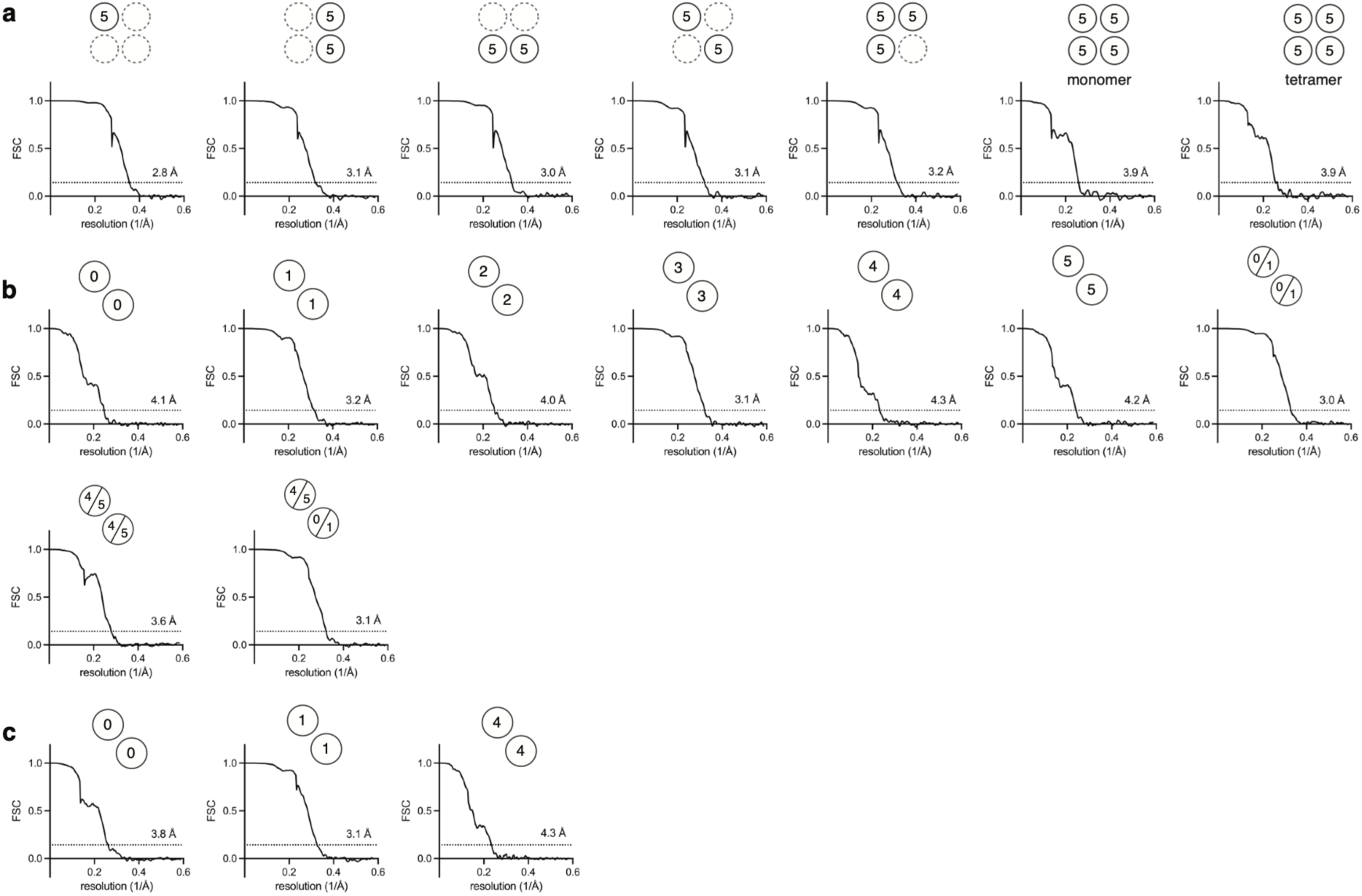
FSC curves for local refinements of structures containing class 5 at various positions (a), and for various combinations of classes at the H355 (b) and linker (c) interfaces. Resolution at FSC=0.143 is indicated.

**Supplementary Figure 6:**
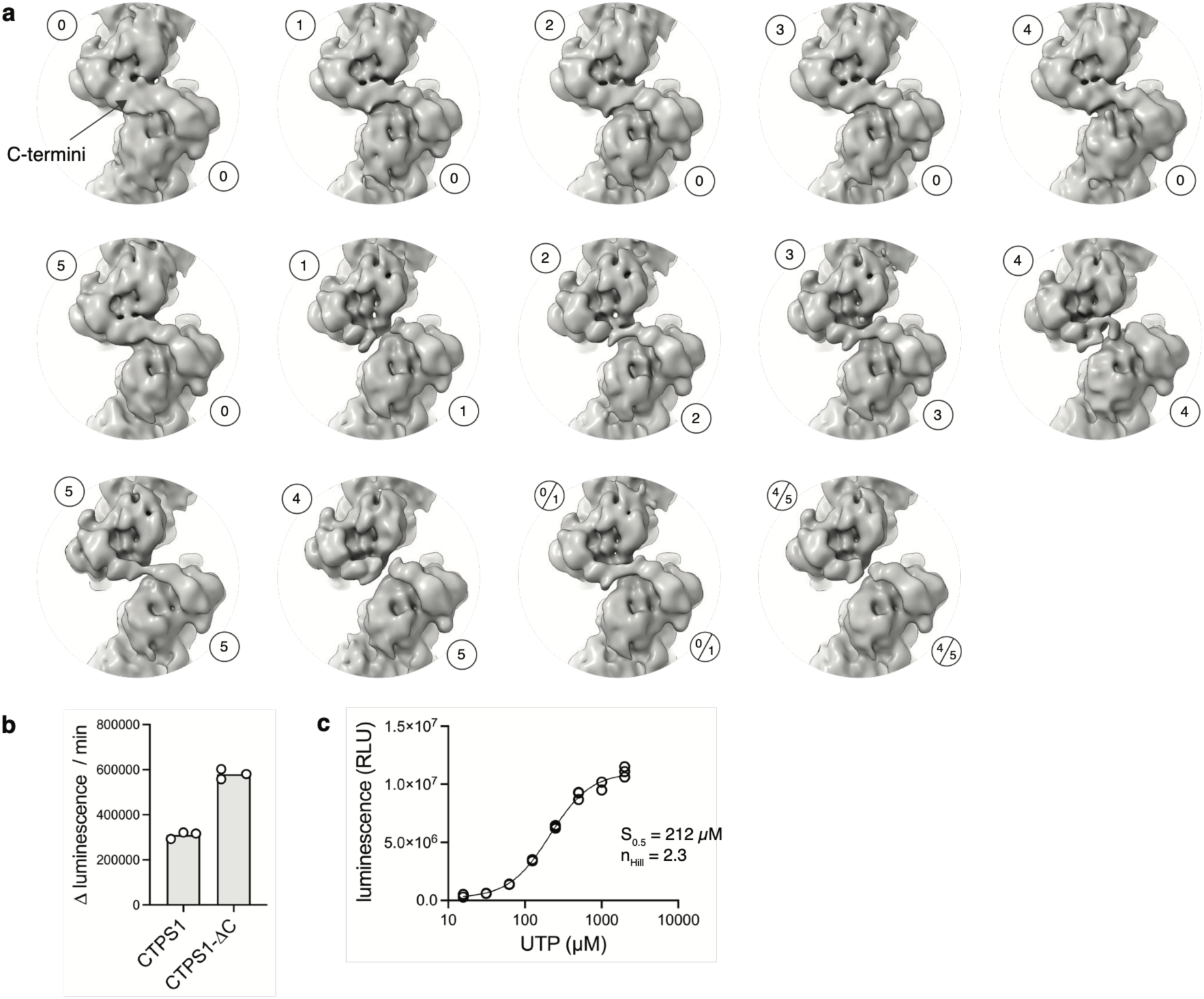
The C-terminus forms a poorly ordered contact across a range of conformational states. **a**, Local refinement of the linker interference for various combinations of classes, filtered to 10Å resolution. **b,** Comparison of activity between wild-type CTPS1 and CTPS1-ΔC. **c,** UTP kinetics curve for CTPS1-ΔC. Data are individual data points for n=3 replicates and bars show means.

**Supplementary Movie 1: The H355 filament interface remains intact across a range of CTPS1 monomer conformations.** Morph between atomic models of two complete monomers associated at the H355 interface, with both monomers from the same class at each step, interpolating through classes 0 to 5. The interface (orange) remains intact and centered on H355 (side chains shown).

**Supplementary Table 1:** Cryo-EM data collection, refinement and validation statistics (CTPS1 with UTP, ATP, and Glutamine)

|  | Consensus<br>(EMDB-79975)<br>(PDB 40CK) | Class 0<br>(EMDB-79784)<br>(PDB 39TM) | Class 1<br>(EMDB-79785)<br>(PDB 39TN) | Class 2<br>(EMDB-79787)<br>(PDB 39TQ) | Class 3<br>(EMDB-79788)<br>(PDB 39TR) | Class 4<br>(EMDB-79789)<br>(PDB 39TV) |
|---|---|---|---|---|---|---|
| **Data collection and processing** |  |  |  |  |  |  |
| Magnification | 105000 | 105000 | 105000 | 105000 | 105000 | 105000 |
| Voltage (kV) | 300 | 300 | 300 | 300 | 300 | 300 |
| Electron exposure (e–/Å<sup>2</sup>) | 40 | 40 | 40 | 40 | 40 | 40 |
| Defocus range (µm) | 0.5-2 | 0.5-2 | 0.5-2 | 0.5-2 | 0.5-2 | 0.5-2 |
| Pixel size (Å) | 0.843 | 0.843 | 0.843 | 0.843 | 0.843 | 0.843 |
| Symmetry imposed | D2 | C1 | C1 | C1 | C1 | C1 |
| Particle images | 1,743,243 | 1,078,633 | 311,869 | 299,185 | 699,734 | 1,090,921 |
| Map resolution (Å) (FSC 0.143) | 2.4 | 2.5 | 2.7 | 2.7 | 2.7 | 2.6 |
| **Refinement** |  |  |  |  |  |  |
| Initial model used (PDB code) | 7MGZ | 7MGZ | 7MGZ | 7MGZ | 7MGZ | 7MGZ |
| Map sharpening *B* factor (Å<sup>2</sup>) | -90.2 | -61.2 | -71.7 | -72.9 | -75.4 | -63.4 |
| Model composition<br>Non-hydrogen atoms<br>Protein residues<br>Ligands | 17404<br>2156<br>4Pi-UTP, ADP, Gln | 5159<br>642<br>4Pi-UTP, ADP, Gln | 5159<br>642<br>4Pi-UTP, ADP, Gln | 5159<br>642<br>4Pi-UTP, ADP, Gln | 5159<br>642<br>4Pi-UTP, ADP, Gln | 5159<br>642<br>4Pi-UTP, ADP, Gln |
| R.m.s. deviations<br>Bond lengths (Å)<br>Bond angles (°) | 0.01<br>1.41 | 0.01<br>1.46 | 0.01<br>1.36 | 0.01<br>1.34 | 0.01<br>1.35 | 0.01<br>1.36 |
| Validation<br>MolProbity score<br>Clashscore<br>Poor rotamers (%) | 0.55<br>0.12<br>0 | 0.55<br>0.10<br>0.2 | 0.98<br>1.07<br>0.2 | 1.06<br>1.26<br>0 | 1.08<br>1.26<br>0 | 0.9<br>0.68<br>0 |
| Ramachandran plot<br>Favored (%)<br>Allowed (%)<br>Disallowed (%) | 98.1<br>1.7<br>0.2 | 97.9<br>1.9<br>0.2 | 97.0<br>2.9<br>0.2 | 96.7<br>3.2<br>0.2 | 96.5<br>3.3<br>0.2 | 97.0<br>2.9<br>0.2 |

**Supplementary Table 2:** Cryo-EM data collection, refinement and validation statistics (CTPS1 with UTP, ATP, Glutamine and GTP)

|  | Consensus<br>(EMDB-79952)<br>(PDB 40BR) | Class 0<br>(EMDB-79778)<br>(PDB 39TF) | Class 1<br>(EMDB-79777)<br>(PDB 39TE) | Class 2<br>(EMDB-79779)<br>(PDB 39TG) | Class 3<br>(EMDB-79780)<br>(PDB 39TH) | Class 4<br>(EMDB-79781)<br>(PDB 39TI) | Class 5<br>(EMDB-79782)<br>(PDB 39TJ) |
|---|---|---|---|---|---|---|---|
| **Data collection and processing** |  |  |  |  |  |  |  |
| Magnification | 105000 | 105000 | 105000 | 105000 | 105000 | 105000 | 105000 |
| Voltage (kV) | 300 | 300 | 300 | 300 | 300 | 300 | 300 |
| Electron exposure (e–/Å<sup>2</sup>) | 40 | 40 | 40 | 40 | 40 | 40 | 40 |
| Defocus range (µm) | 0.5-2 | 0.5-2 | 0.5-2 | 0.5-2 | 0.5-2 | 0.5-2 | 0.5-2 |
| Pixel size (Å) | 0.843 | 0.843 | 0.843 | 0.843 | 0.843 | 0.843 | 0.843 |
| Symmetry imposed | D2 | C1 | C1 | C1 | C1 | C1 | C1 |
| Particle images | 1,510,378 | 661,424 | 659,891 | 659,153 | 567,549 | 673,870 | 695,999 |
| Map resolution (Å)(FSC 0.143) | 2.4 | 2.7 | 2.6 | 2.6 | 2.6 | 2.8 | 2.7 |
| **Refinement** |  |  |  |  |  |  |  |
| Initial model used (PDB code) | 7MGZ | 7MGZ | 7MGZ | 7MGZ | 7MGZ | 7MGZ | 7MGZ |
| Map sharpening *B* factor (Å<sup>2</sup>) | -93.2 | -81.1 | -78.4 | -79.5 | -73.6 | -58.1 | -84.7 |
| Model composition<br>Non-hydrogen atoms<br>Protein residues<br>Ligands | 17404<br>2156<br>4Pi-UTP, ADP, Gln | 5159<br>642<br>4Pi-UTP, ADP, Gln | 5277<br>654<br>4Pi-UTP, ADP, Gln, GTP | 5159<br>642<br>4Pi-UTP, ADP, Gln | 5159<br>642<br>4Pi-UTP, ADP, Gln | 5154<br>642<br>UTP, ADP, Gln | 5154<br>642<br>UTP, ADP, Gln |
| R.m.s. deviations<br>Bond lengths (Å)<br>Bond angles (°) | 0.01<br>1.42 | 0.01<br>1.36 | 0.01<br>1.4 | 0.01<br>1.35 | 0.01<br>1.35 | 0.01<br>1.43 | 0.01<br>1.36 |
| Validation<br>MolProbity score<br>Clashscore<br>Poor rotamers (%) | 0.5<br>0<br>0 | 1.11<br>1.36<br>0 | 0.86<br>0.86<br>0 | 0.8<br>0.58<br>0 | 0.9<br>0.97<br>0 | 1.19<br>1.65<br>0 | 0.98<br>0.87<br>0 |
| Ramachandran plot<br>Favored (%)<br>Allowed (%)<br>Disallowed (%) | 98.5<br>1.4<br>0.2 | 96.4<br>3.5<br>0.2 | 97.5<br>2.3<br>0.2 | 97.5<br>2.4<br>0.2 | 97.3<br>2.7<br>0 | 96<br>3.8<br>0.2 | 96.7<br>3.2<br>0.2 |

**Supplementary Table 3:**
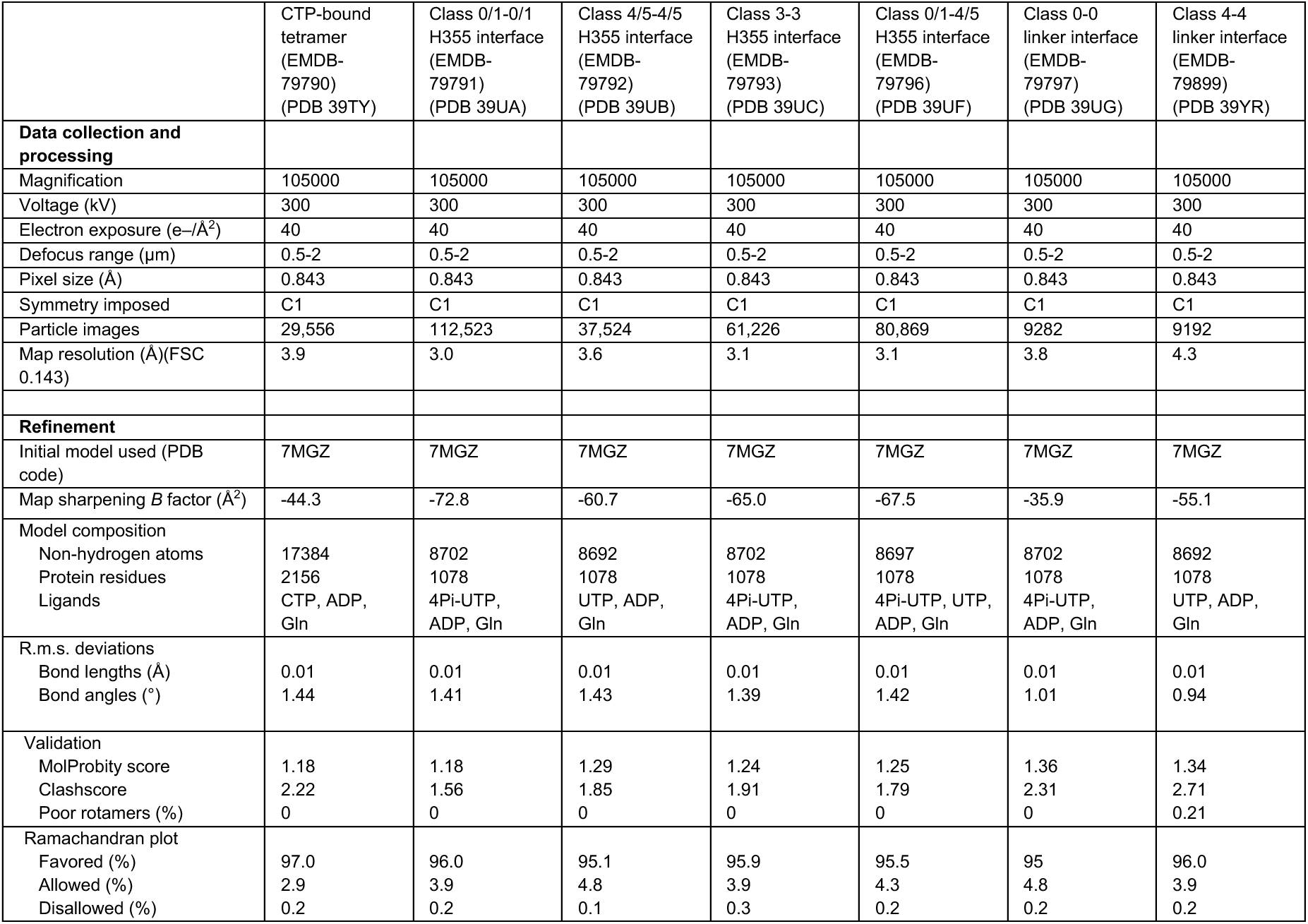
Cryo-EM data collection, refinement and validation statistics (CTPS1 with UTP, ATP, Glutamine and GTP; CTP-bound tetramer and filament interfaces)

|  | CTP-bound tetramer<br>(EMDB-79790)<br>(PDB 39TY) | Class 0/1-0/1 H355 interface<br>(EMDB-79791)<br>(PDB 39UA) | Class 4/5-4/5 H355 interface<br>(EMDB-79792)<br>(PDB 39UB) | Class 3-3 H355 interface<br>(EMDB-79793)<br>(PDB 39UC) | Class 0/1-4/5 H355 interface<br>(EMDB-79796)<br>(PDB 39UF) | Class 0-0 linker interface<br>(EMDB-79797)<br>(PDB 39UG) | Class 4-4 linker interface<br>(EMDB-79899)<br>(PDB 39YR) |
|---|---|---|---|---|---|---|---|
| **Data collection and processing** |  |  |  |  |  |  |  |
| Magnification | 105000 | 105000 | 105000 | 105000 | 105000 | 105000 | 105000 |
| Voltage (kV) | 300 | 300 | 300 | 300 | 300 | 300 | 300 |
| Electron exposure (e–/Å<sup>2</sup>) | 40 | 40 | 40 | 40 | 40 | 40 | 40 |
| Defocus range (µm) | 0.5-2 | 0.5-2 | 0.5-2 | 0.5-2 | 0.5-2 | 0.5-2 | 0.5-2 |
| Pixel size (Å) | 0.843 | 0.843 | 0.843 | 0.843 | 0.843 | 0.843 | 0.843 |
| Symmetry imposed | C1 | C1 | C1 | C1 | C1 | C1 | C1 |
| Particle images | 29,556 | 112,523 | 37,524 | 61,226 | 80,869 | 9282 | 9192 |
| Map resolution (Å)(FSC 0.143) | 3.9 | 3.0 | 3.6 | 3.1 | 3.1 | 3.8 | 4.3 |
| **Refinement** |  |  |  |  |  |  |  |
| Initial model used (PDB code) | 7MGZ | 7MGZ | 7MGZ | 7MGZ | 7MGZ | 7MGZ | 7MGZ |
| Map sharpening *B* factor (Å<sup>2</sup>) | -44.3 | -72.8 | -60.7 | -65.0 | -67.5 | -35.9 | -55.1 |
| Model composition<br>Non-hydrogen atoms<br>Protein residues<br>Ligands | 17384<br>2156<br>CTP, ADP, Gln | 8702<br>1078<br>4Pi-UTP, ADP, Gln | 8692<br>1078<br>UTP, ADP, Gln | 8702<br>1078<br>4Pi-UTP, ADP, Gln | 8697<br>1078<br>4Pi-UTP, UTP, ADP, Gln | 8702<br>1078<br>4Pi-UTP, ADP, Gln | 8692<br>1078<br>UTP, ADP, Gln |
| R.m.s. deviations<br>Bond lengths (Å)<br>Bond angles (°) | 0.01<br>1.44 | 0.01<br>1.41 | 0.01<br>1.43 | 0.01<br>1.39 | 0.01<br>1.42 | 0.01<br>1.01 | 0.01<br>0.94 |
| Validation<br>MolProbity score<br>Clashscore<br>Poor rotamers (%) | 1.18<br>2.22<br>0 | 1.18<br>1.56<br>0 | 1.29<br>1.85<br>0 | 1.24<br>1.91<br>0 | 1.25<br>1.79<br>0 | 1.36<br>2.31<br>0 | 1.34<br>2.71<br>0.21 |
| Ramachandran plot<br>Favored (%)<br>Allowed (%)<br>Disallowed (%) | 97.0<br>2.9<br>0.2 | 96.0<br>3.9<br>0.2 | 95.1<br>4.8<br>0.1 | 95.9<br>3.9<br>0.3 | 95.5<br>4.3<br>0.2 | 95<br>4.8<br>0.2 | 96.0<br>3.9<br>0.2 |

